# MCFlow: integrated open-source software for analysing ratiometric probes in flow cytometry

**DOI:** 10.64898/2026.12.13.773192

**Authors:** Cenk O. Gurdap, Maria Tsiokou, Federico Pietrocola, Erdinc Sezgin

## Abstract

Cellular states are shaped by biophysical and metabolic properties that can be measured using ratiometric fluorescent probes combined with multicolor flow cytometry. However, analysis of these data often requires proprietary software and custom coding, limiting accessibility and reproducibility. Here, we present MCFlow, an open-source desktop application that provides a streamlined workflow for the analysis of ratiometric flow cytometry data, from raw data processing to statistical analysis and figure generation.

## Main text

Cellular function, response and activity depend not only on which proteins a cell expresses, but also on its collective physical, chemical and metabolic state. For example, membrane fluidity shapes receptor clustering, signal transduction and immune synapse formation^1,2^ and is altered in cancer and infection^3,4^; redox state and mitochondrial activity likewise govern signalling, immune activation and cell fate^5,6^. Environment-sensitive fluorescent probes are commonly used to report such states through shifts in their emission spectrum rather than their intensity, enabling ratiometric readouts that are largely independent of probe concentration and cell size. For instance, Pro12A and NR12S report membrane order^7^, C11-BODIPY lipid peroxidation^8^ and JC-1 mitochondrial membrane potential^9^, and more ratiometric probes are being developed for many other cellular properties. Previously used with flow cytometry to analyse a single cell type^10^, these probes are now combined with multicolour antibody panels on conventional and spectral cytometers, so that biophysical state and immunophenotype are measured simultaneously across tens of cell types and hundreds of thousands of single cells directly from human material^11,12^. Such measurements reveal how these collective cellular properties contribute to cell states and disease. Analysis of such data, however, currently requires a combination of vendor software behind a paywall and custom scripting, a bottleneck that limits reproducibility and keeps the approach inaccessible to researchers without expertise in both flow cytometry and molecular probes. Here, we present MCFlow, an open-source desktop application that guides users step by step through the complete analysis of ratiometric flow cytometry experiments, from raw data to statistics and figures **(Fig. 1)**.

**Fig. 1:**
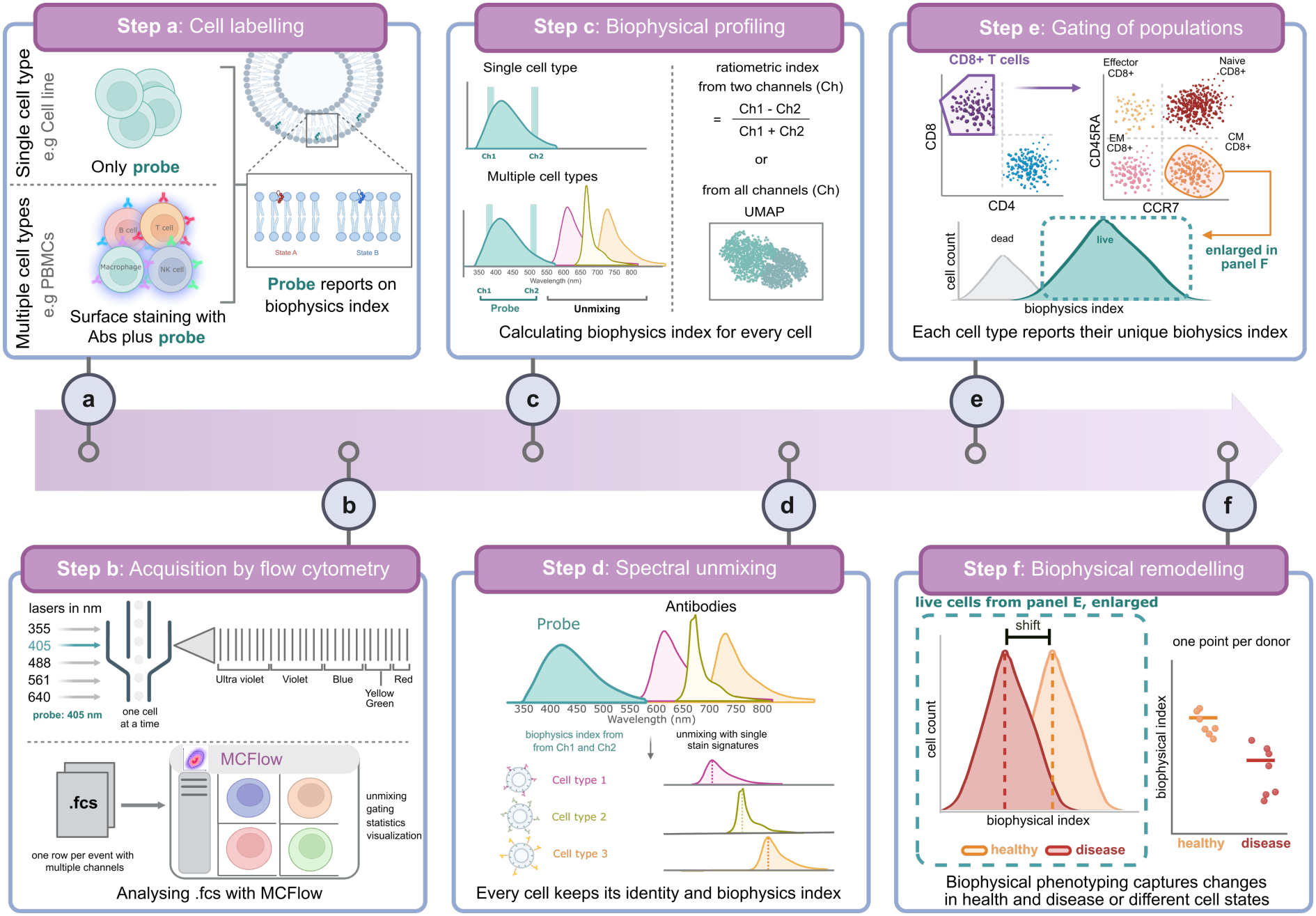
Overview of MCFlow analysis pipeline. **(a)** Labelling. A single cell type, such as a cultured line, is stained with an environment sensitive ratiometric probe (here, Pro12A for membrane order); multiple cell types, as in blood, are stained with an antibody panel that distinguishes them together with the same probe, so that every cell carries both an identity and a biophysical reporter. **(b)** Acquisition. Events are recorded individually on a five-laser spectral cytometer (355, 405, 488, 561 and 640 nm), whose ultraviolet, violet, blue, yellow-green and red detector arrays record the complete emission spectrum of each event. The resulting FCS file is the input to MCFlow. **(c)** Biophysical profiling. For a single cell type, the ratiometric index (here, membrane order) is computed per event as the normalised difference of two emission bands, (Ch1 − Ch2)/(Ch1 + Ch2); for multiple cell types the spectrum of the probe must first be separated from those of the antibodies by unmixing. Alternatively, events may be projected using all detectors with UMAP rather than a selected pair. **(d)** Unmixing. Reference signatures measured from single-stain controls separate the contribution of the probe from that of each antibody, so that every cell retains both its identity and its index value. **(e)** Gating. A cell type is identified from its markers, and the viable cells within it are identified from the index distribution. **(f)** Biophysical remodelling. The index of one identified viable cell type is compared between conditions, a median per donor.

MCFlow takes raw .fcs files from cells stained with an environment-sensitive probe alone or together with an antibody panel **(Fig. 1a,b)**. For every event it computes, a ratiometric index as the normalized difference between two user-specified emission detectors, or alternatively projects events using all detectors with uniform manifold approximation and projection (UMAP) **(Fig. 1c)**. Throughout, we use membrane order reported by Pro12A as the example index. For multicolour samples, spectral unmixing or conventional compensation separates the probe from each antibody, so that every event retains both an identity and an index value **(Fig. 1d)**. Populations are then detected automatically by Gaussian mixture modelling, cell types are defined by hierarchical gating, and the index of each subset is compared across conditions with built-in statistics and publication-quality figure export **(Fig. 1e,f)**. The complete analysis is performed within the application, without export to, or scripting in, a second tool. Each automatic decision (gate placement, number of populations, position of a boundary) is a starting point that users can edit, propagate across samples or restore, so that every analytical choice is explicit, reversible and recorded **(Supplementary Note 1)**.

We showcase MCFlow in four settings, each exercising a different part of the pipeline **(Supplementary Note 2, Supplementary Figs. 1–6)**. In the simplest, a single cell type stained with the probe alone, MCFlow traces the scatter gate, computes the index, fits its distribution and compares conditions without any user-drawn gate, illustrated with wild-type and flippase-deficient cells^13^ **(Supplementary Figure 1)**.

Determining the number of distinct populations (e.g., biophysical states) correctly is central to biophysical analysis. MCFlow selects this number from the data rather than fixing it in advance and labels each population, so that statistics are reported for the relevant state only. In cells treated with methyl-β-cyclodextrin (MBCD)^12^, it resolves several states where untreated cells show one single state **(Supplementary Fig. 2)**.

Measuring the index on identified cell types requires the probe to be separated form an antibody panel. MCFlow’s unmixing module builds reference signatures from single-stain, unstained and autofluorescence controls on cells or beads **(Supplementary Fig. 3)**. It assigns each control to its detector by how much brighter the control is than the unstained control, rather than by absolute brightness, so that strong autofluorescence does not misalign dim fluorophores, and for bead controls subtract the negative population on raw intensities before normalization. Before the matrix is applied, MCFlow reports the pairwise cosine similarity of all reference spectra the condition number of the system, so that poorly separatable panels are visible to the user **(Supplementary Note 1)**.

We then showcased the analysis of peripheral blood mononuclear cells (PBMCs) left untreated or treated with sphingomyelinase (SMase, an enzyme changing the membrane order), stained with Pro12A and an antibody panel. In its multiple cell type mode, MCFlow adds a singlet gate, interprets the index distribution for viability, and plots the index against acquisition time to flag drift, such as probe internalization, during the run **(Supplementary Fig. 4a**,**b)**. A cell-type gating strategy defined once on a shared worksheet is then applied to each sample in turn, so that every subset descends from the viable singlet gate and carries an index value measured on the same events from which its identity was assigned **(Supplementary Fig. 4c)**. The index of every subset is then compared between conditions in a single step **(Supplementary Fig. 4d)**.

Spectral cytometry is not a requirement. Because the index is a normalized difference of two emission bands, it can equally be computed from two filtered channels. Only the model of spectral overlap changes, from an unmixing matrix to a square compensation matrix. MCFlow builds this matrix from single stains on beads and cells, each referenced to its own recorded negative baseline **(Supplementary Fig. 5)**. After this step, the pipeline is the same as spectral pipeline detailed above. We showed an example of conventional flow cytometer with a four-antibody panel for blood left untreated or treated with MBCD **(Supplementary Fig. 6)**.

In these examples, we used membrane order as the biophysical parameter, yet MCFlow computes the index from any user-specified pair of detectors and can therefore be applied to other ratiometric probes, giving it a broad range of applications. Steps that interpret the index, such as population labels and viability calling, are currently optimized to membrane order probes, but extending these to other probe classes, such as those reporting lipid peroxidation or mitochondrial potential, is trivial once their photophysical properties (e.g., emission window, reference wavelengths, lasers and detectors to use) are known. We incorporate additional probe classes and instrument configurations incrementally and, given the breadth of probes and instruments in use, hope that this expansion becomes a community effort. By making the complete analysis of biophysical cytometry open, guided and reproducible, MCFlow lowers the barrier to measuring the physical and chemical state of cells alongside their identity.

## Data Availability

Data presented in Fig. 1 and Supplementary Figs. 1–6 are available from Figshare at doi: 10.17044/scilifelab.35076625.

## Code Availability

MCFlow is freely available at https://github.com/cenkgurdap/MCFlow with video tutorials at https://www.youtube.com/watch?v=rL3dO8vWtso.

## Acknowledgment

We thank the Sezgin and Pietrocola laboratories for feedback on the software.

## Author Contributions

C.O.G. and E.S. conceived of and designed the experiments. C.O.G. and M.T. collected the samples from healthy individuals and performed the experiments. E.S. and F.P. provided tools and scientific insights. C.O.G. and E.S. co-wrote the paper. All authors read and corrected the paper.

