## Supplementary Figures and Methods for "MCFlow: integrated open-source software for analysing ratiometric probes in flow cytometry"

cenk.gurdap@ki.se

erdinc.sezgin@ki.se

### Supplementary materials

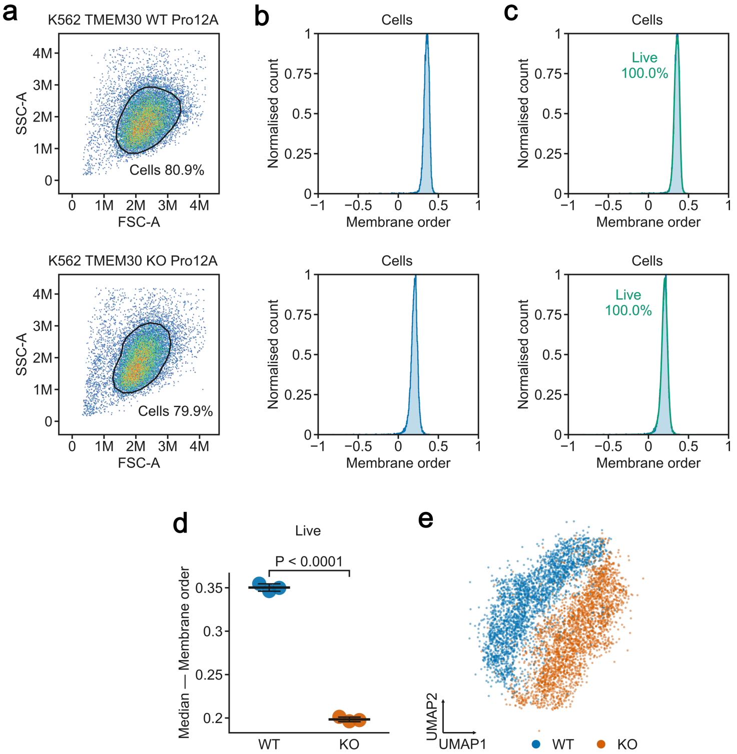


**Supplementary Fig. 1: Biophysical phenotyping within a homogeneous cell population.** **(a)** Automatically traced scatter gate as Cells on FSC-A × SSC-A for K562 WT (top) and KO (bottom) cells, stained with Pro12A alone. **(b)** Membrane order of the gated events, displayed on the fixed interval from −1 to 1 implied by the definition of biophysical property membrane order; the y axis is normalised count. **(c)** The same distributions with the fitted Gaussian mixture overlaid (green). Both genotypes return a single component, Live. **(d)** Median membrane order of the population Cells/Live, one value per sample, with the mean ± s.d. of the three replicates; n = 3 tubes per genotype. Welch two-tailed unpaired *t*-test on the per-sample medians, $P < 0.0001$. **(e)** Two-dimensional projection of the same six samples over all 64 fluorescence detectors instead of a ratio using 6,000 events sampled evenly across the acquisitions, arcsinh-transformed with a cofactor of 1,000, random seed 42. Colour denotes genotype.

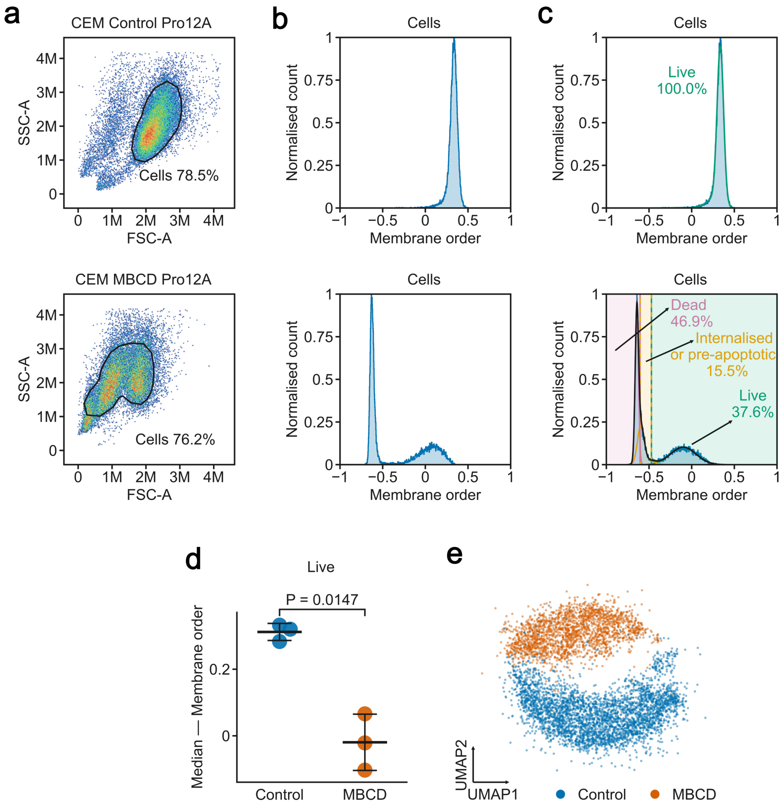


**Supplementary Fig. 2: Biophysical phenotyping within a heterogeneous cell population after pharmacological perturbation.** **(a)** Automatically traced scatter gate as Cells on FSC-A × SSC-A for CEM untreated control (top) and MBCD treated (bottom) cells, stained with Pro12A alone. **(b)** Membrane order of the gated events, fixed interval from −1 to 1, normalised count. **(c)** The same distributions with the fitted mixture overlaid and each resolved population shaded. The untreated tube returns one component, labelled Live; the treated tube returns three, labelled Dead, Internalised/pre-apoptotic, and Live. **(d)** Median membrane order of the population Cells/Live, one value per sample, mean ± s.d. of three replicates; n = 3 tubes per condition. Welch two-tailed unpaired *t*-test, $P = 0.0147$. **(e)** Two-dimensional projection of the same six samples over all 64 fluorescence detectors, 6,000 events, arcsinh with a cofactor of 1,000, seed 42. Colour denotes condition.

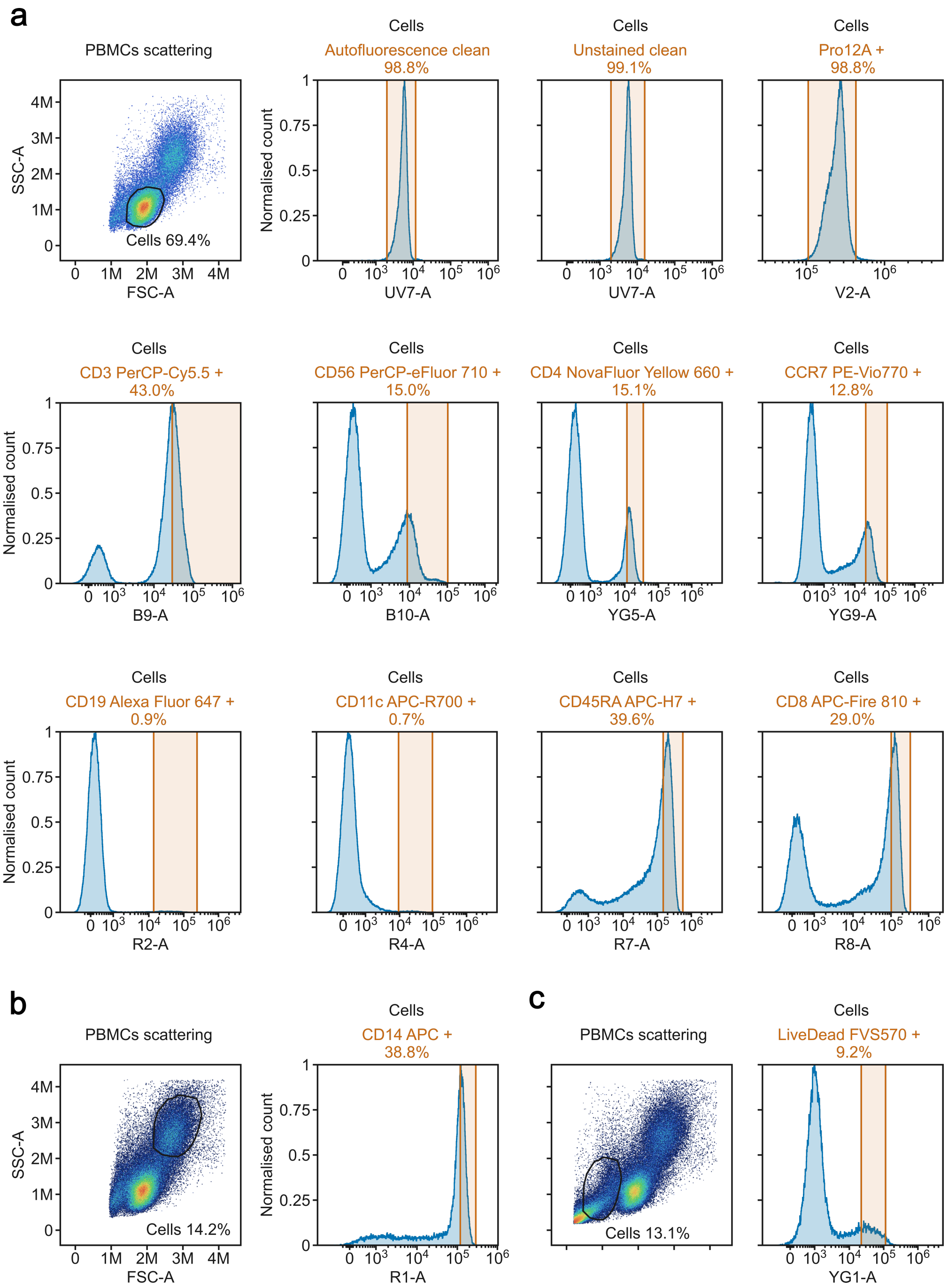



**Supplementary Fig. 3: Unmixing multicolour spectra of probe and antibodies.** **(a)** Coarse scatter gate on the unstained or autofluorescence cell control, FSC-A × SSC-A as Cells. Then, eleven cell controls. Each control displayed on the peak detector identified for it, with the gate defining the population that contributes to its signature. **(b)** Coarse scatter gate on monocytes cell control, FSC-A × SSC-A. Then, its marker, CD14, displayed on the peak detector identified for it, with the gate defining the population that contributes to its signature. **(c)** Coarse scatter gate on LiveDead cell control, FSC-A × SSC-A. Then, its marker, FVS570, displayed on the peak detector identified for it, with the gate defining the population that contributes to its signature.

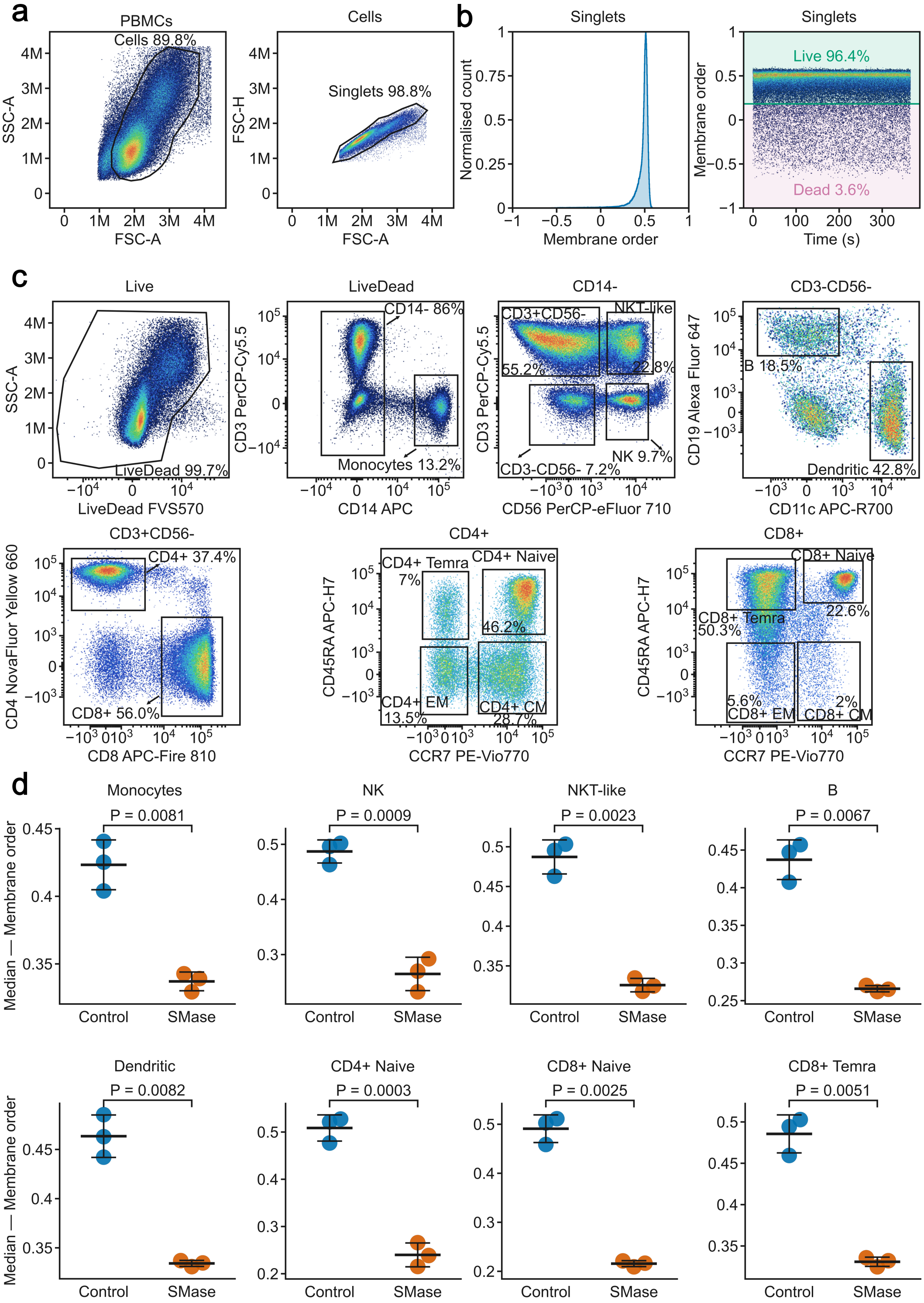


**Supplementary Fig. 4: Linking immunophenotype and biophysical state on the same cells.**

Peripheral blood mononuclear cells from healthy donors, left either untreated (Control) or treated with sphingomyelinase (SMase), stained with the antibody panel of Supplementary Fig. 3 together with Pro12A and unmixed using the matrix constructed from those controls. **(a,b)** The four shared steps of the biophysics pipeline for one donor: the traced Cells gate on FSC-A × SSC-A; the singlet gate on FSC-A × FSC-H; the membrane order distribution of the singlets with the fitted mixture overlaid and the single viability boundary applied; and membrane order against acquisition time over the same singlets, with the viable and dead intervals overlaid, as a control for probe internalisation during the run. **(c)** The cell-type gating strategy, defined once on a single shared worksheet and applied to each donor in turn. All gates descend from Live, so that every subset is viability- and doublet-filtered by construction. Percentages are those of the donor shown. **(d)** Median membrane order per donor for each subset, Control against SMase, one value per donor with mean ± s.d.; $n = 3$ donors per group. Welch two-tailed unpaired *t*-tests on the per-donor medians: Monocytes, $P = 0.0081$; NK, $P = 0.0009$; NKT-like, $P = 0.0023$; B, $P = 0.0067$; Dendritic, $P = 0.0082$; CD4+ Naive, $P = 0.0003$; CD8+ Naive, $P = 0.0025$; CD8+ Temra, $P = 0.0051$.

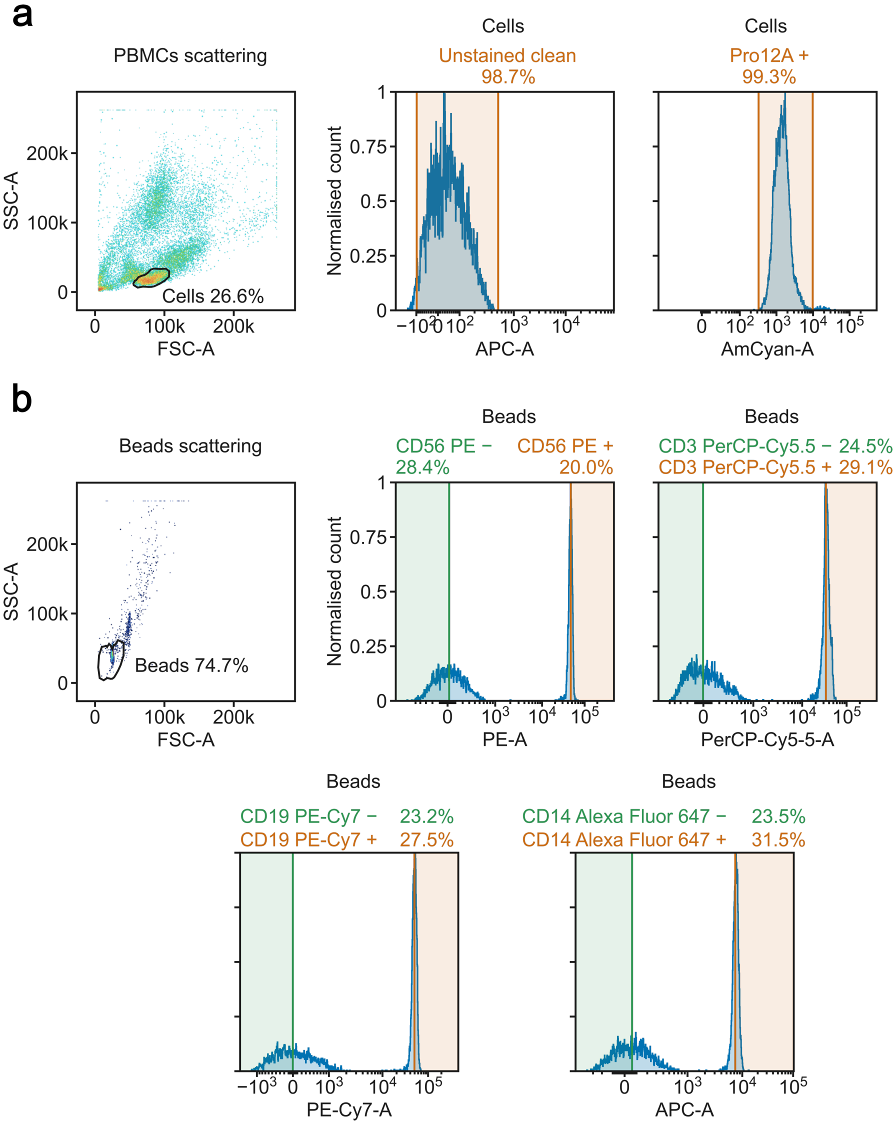



**Supplementary Fig. 5: Building a compensation matrix from a conventional cytometer.** **(a)** Coarse scatter gate traced as Cells on FSC-A × SSC-A for the unstained cell control. The two cell controls, each displayed on the detector identified for it, carrying the gate that defines the population contributing its signature: the unstained control on APC-A and the Pro12A control on AmCyan-A. **(b)** Coarse scatter gate on a bead control, FSC-A × SSC-A. The four antibody single stains on compensation beads: CD56 PE on PE-A, CD3 PerCP-Cy5.5 on PerCP-Cy5-5-A, CD19 PE-Cy7 on PE-Cy7-A and CD14 AF647 on APC-A, each carrying a negative and a positive gate drawn on the same tube. Percentages are of the parent population.

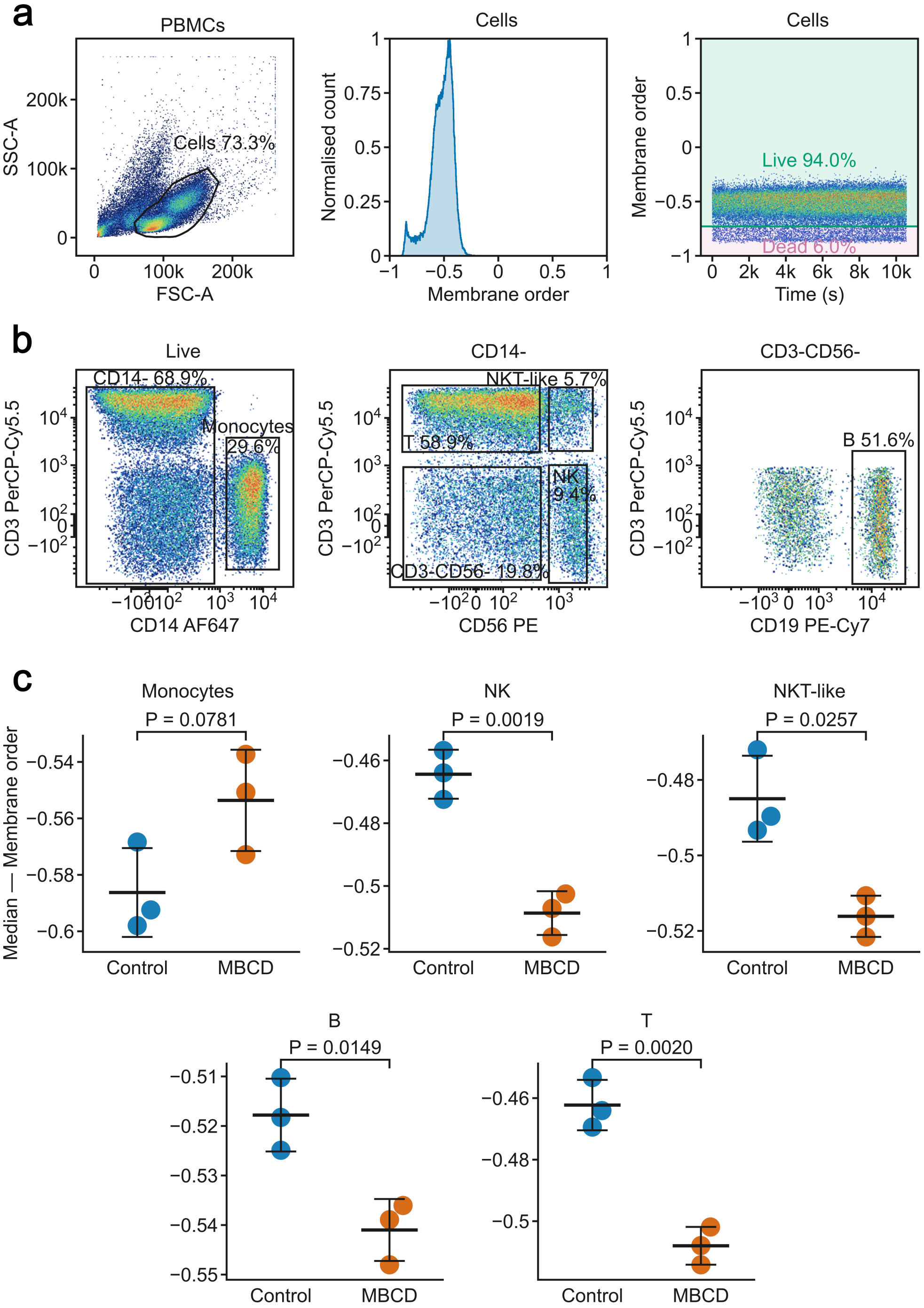


**Supplementary Fig. 6: Biophysical phenotyping with a conventional cytometer.** Peripheral blood from six samples, three untreated (Control) and three treated with methyl-β-cyclodextrin (MBCD), stained with the four-colour panel of Supplementary Fig. 5 together with Pro12A, acquired on the same conventional flow cytometer and compensated with the matrix built there. **(a)** The biophysics pipeline in multiple cell type mode for one donor: the automatically traced Cells gate on FSC-A × SSC-A; the membrane order distribution of the gated cells with the fitted overlaid and the single viability boundary applied, giving Live and Dead; and membrane order against acquisition time over the same population, with the viable and dead intervals overlaid, as a control for probe internalisation during the run. **(b)** The cell-type gating strategy, defined once on a single shared worksheet and applied to each donor in turn. All gates descend from Live, so every subset carries the viability assignment made on membrane order. Percentages are those of the donor shown. Identity is read from the compensated abundances; membrane order is computed from the Pacific Blue-A and AmCyan-A detectors as recorded. **(c)** Median membrane order per donor for each of five subsets, Control against MBCD, one value per donor with mean ± s.d.; $n = 3$ donors per group. Welch two-tailed unpaired t-tests on the per-donor medians: Monocytes, $P = 0.0781$; NK, $P = 0.0019$; NKT-like, $P = 0.0257$; B, $P = 0.0149$; T, $P = 0.002$.

### Supplementary Note 1: MCFlow pipeline in detail

#### *Overview of MCFlow analysis pipeline*

MCFlow is a desktop application that processes flow cytometry data from raw instrument output to population-resolved biophysical and immunophenotypic readouts **(Fig. 1)**. Cells are labelled either with an environment-sensitive probe alone, when the sample comprises a single defined population such as a cultured line, or with the probe together with a multicolour antibody panel, when several cell types are to be resolved in parallel **(Fig. 1a)**[1,2]. Acquisition on a spectral flow cytometer excites the probe across multiple laser lines and records its emission across the full detector array rather than in a single filtered band, yielding an .fcs file with one row per event and one column per detector **(Fig. 1b)**. From this input, MCFlow computes a ratiometric index for every event as a normalised difference between two emission bands **(Fig. 1c)**. Alternatively, the full spectrum can be used in place of a chosen detector pair to project each event with Uniform Manifold Approximation and Projection (UMAP). Spectral unmixing separates the contribution of the probe from that of each antibody in a multicolour sample, so that every event retains both an identity and an index value **(Fig. 1d)**. Hierarchical gating identifies the cell type of interest from its markers and cell viability from the index distribution **(Fig. 1e)**, after which the index of a defined subset is compared across conditions **(Fig. 1f)**. The complete analysis is performed within the MCFlow application, without export to, or scripting within, a second tool.

##### *Biophysical phenotyping within a homogeneous cell population*

We first applied MCFlow to K562 cells, either wild type (WT) or deficient for TMEM30 (KO), the β-subunit required for P4-ATPase flippase activity and, consequently, for retention of phosphatidylserine on the inner leaflet of the plasma membrane[1], stained with the membrane-order probe Pro12A alone. The pipeline takes no action until the user initiates MCFlow's biophysics pipeline for a single cell type. Its first step places a scatter gate by default around the dense region of each sample's forward scatter (FSC-A) and side scatter (SSC-A) distribution **(Supplementary Fig. 1a)**. MCFlow traces a star-shaped outline about the centroid of the distribution at the density contour enclosing 80% of binned events, corresponding to the outline conventionally drawn by hand, and produces it as an editable polygon whose vertices the users may adjust. Experienced users may instead replace the gate or apply a shared gate across samples. The second step establishes which biophysical property is being measured and with which probe, and creates the corresponding parameter: membrane order measured with Pro12A resolves to the generalised polarisation of the ordered and disordered emission bands, computed for each event as (V1-A − V7-A)/(V1-A + V7-A) for a Cytek Aurora 5-laser configuration, using the violet-excited detectors centred at 428 nm and 542 nm. The equation, the two detectors, and the wavelength band collected by each are displayed at this step. Users can select different detector nomenclature to match their own probe or instrument. The third step displays the distribution of the property within the gated population over the fixed interval from −1 to 1 **(Supplementary Fig. 1b)**.

The fourth step fits the distribution with a Gaussian mixture model and selects the best number of components using the Bayesian information criterion. A component is kept only if it contains at least 2% of the events and lies at least 1.5 pooled standard deviations from its neighbour. For both K562 WT and KO samples, the selected model contains a single component **(Supplementary Fig. 1c)**, so the gated population is automatically created and labelled as “Live”, and reported as one membrane order population. From this point, the remainder of the analysis uses the standard functionality: the statistics panel reports the median membrane order of the population Cells/Live for each tube, and the comparison chart plots one value per tube alongside the mean and standard deviation of the three replicates **(Supplementary Fig. 1d)**. KO cells exhibited substantially lower membrane order than WT cells, consistent with the previous reports suggesting higher order for outer and lower order for inner leaflet[3]. This order asymmetry is largely maintained by cholesterol abundance in the outer leaflet[4] and is abolished when membrane asymmetry is disturbed[1]. The same samples can also be examined without reference to this two-channel model. Rather than reducing each event to a ratio of two detectors, the UMAP module projects it into the space of all 64 fluorescence detectors, using 6,000 events sampled evenly across the acquisitions **(Supplementary Fig. 1e)**, separating WT and KO cells at single-cell resolution. While less quantitative, UMAP has better separation power since it employs all channels rather than only two.

##### ***Biophysical phenotyping within a heterogeneous cell population after pharmacological perturbation***

A crucial part of biophysical analysis is whether the number of distinct populations is determined correctly. We therefore applied the same pipeline to CEM cells stained with Pro12A alone and left either untreated (Control) or treated with methyl-β-cyclodextrin (MBCD)[2], which extracts cholesterol from the plasma membrane. Automatic gate placement proceeded as before **(Supplementary Fig. 2a)**. The scatter distribution of the treated sample was displaced relative to the untreated sample and contained an additional lower-scatter population, consistent with cell death or a pre-apoptotic state. The lower-scatter population in this experiment is likely to comprise dead cells, but light scatter alone does not establish viability; a dedicated viability stain would ordinarily be required. We recently showed, however, that such a stain can be replaced by Pro12A itself: once a cell loses membrane integrity and the dye is no longer confined to the plasma membrane but internalises into intracellular organelles, it reports the substantially lower membrane order of those organelle membranes, providing a viability readout[2].

Next, the property and distribution steps were identical to the preceding experiment **(Supplementary Fig. 2b)**. The two datasets diverge at the fitting step: the untreated samples returned a single component, as the K562 samples had, whereas the treated samples returned three **(Supplementary Fig. 2c)**, a narrow and high fluid population at the low end of the axis, a small intermediate population, and a more ordered population. The pipeline labels these populations, ranked from most to least ordered, using the registry associated with the property: Live, Internalised/pre-apoptotic, and Dead. For a single cell type, these labels correspond to defined states: the most ordered population represents intact cells with the probe resident in the plasma membrane; the least ordered population represents cells that have lost membrane integrity; and the intermediate population represents cells undergoing death, or cells in which the probe has been internalised into organelle membranes that are more fluid than the plasma membrane. Statistical analysis followed as before **(Supplementary Fig. 2d)**. MBCD reduced the median membrane order of the Live population and increased its dispersion, as expected from removal of the cholesterol that orders the surrounding acyl chains. As in the preceding experiment, the samples were also projected into the space of all 64 detectors rather than onto the selected pair, and untreated and treated samples separated at single-event resolution **(Supplementary Fig. 2e)**.

Each automatic decision described above is a starting point that users may revise. The scatter gate can be redrawn; the component count can be specified rather than fitted; and a fitted boundary can be repositioned, in which case the share and mean displayed for each population are recomputed from the events on either side of the new boundary rather than read from the model parameters. A boundary can be propagated from one sample to all others, so that a single threshold governs an experiment, or retained per sample where samples differ, and a boundary that has been moved can be restored to its fitted position. Which of these options is appropriate is an experimental judgement; the interface is designed to make each such decision explicit, reversible, and recorded.

##### ***Unmixing multicolour spectra of probe and antibodies***

The two experiments described above use only a biophysical probe (a single fluorophore) and thus require no spillover model. Resolving membrane order on identified cell types requires the probe to be separated from a full antibody panel, which is the function of the unmixing module, and which MCFlow can perform whether the panel is purely immunophenotypic or additionally carries a biophysical probe.

We used a reference set of thirteen controls: nine antibody single stains and one LiveDead dye (optional) on cells, together with three cell controls comprising Pro12A, an unstained tube, and an autofluorescence tube (replicated file of the unstained sample). The unmixing pipeline comprises three main steps before computing the unmixing matrix. The first selects which of the loaded samples are reference controls. The second step assigns each control a role (single stain, unstained, or autofluorescence) and an identity. For each single stain, it also records the negative baseline: a separate unstained control for cell-based stains, or the negative population within the same tube for beads. The third step generates one worksheet per reference control and presents them in detector order **(Supplementary Fig. 3)**. Each worksheet carries a coarse scatter gate, traced as in the biophysics pipeline, for the unstained or autofluorescence cell control **(Supplementary Fig. 3a)**. Later, the gating can be modified for monocytes and for LiveDead controls **(Supplementary Fig. 3b-c)**. In addition to the scatter plots, a histogram displays the reference control on the detector identified for it, together with the gate that defines the population contributing to its signature **(Supplementary Fig. 3a-c)**.

The detector on which a reference control is gated is identified automatically. Unstained or autofluorescence controls are brightest on UV7-A, the ultraviolet-excited detector centred at 514 nm. For single stain antibodies, since cellular autofluorescence in the ultraviolet region exceeds the contribution of a far-red dye in its own channel by an order of magnitude, selection by absolute brightness would therefore assign far-red antibodies to UV7-A, which is neither their emission maximum nor their correct excitation line, misassigning several antibody fluorophores in a peripheral blood panel of this kind. MCFlow instead ranks detectors by how much brighter the single-stain control is than the unstained control in the same detector. To prevent noise in dim detectors from being selected, the unstained value is never allowed to fall below one quarter of the median background across the panel. Under this rule, Pro12A was assigned to V2-A (443 nm) and each antibody to its own detector **(Supplementary Fig. 3a-c)**. Beads carry no strong autofluorescence, so the absolute rule is adequate for them; supplying the baseline renders a single rule correct for both, as required by a mixed bead-and-cell reference set.

A signature is then extracted as the per-detector median of the gated positive population, normalised so that its brightest detector reads unity. The median is used in preference to the mean because single-stain controls frequently contain a small number of unusually bright aggregates that displace a mean from the true peak. For a bead control, the negative population's spectrum is subtracted from the positive population's spectrum first, using their original raw intensity values, before either spectrum is normalised. This distinction is related to source of the controls: the negative population of a bead is between 100- and 230-fold dimmer than its positive population, so subtracting two peak-normalised spectra removes the background at approximately two hundred times its true amplitude and reduces the majority of the detector array to zero. Then, the weighted least-squares fit is used, in which each detector is weighted by the reciprocal of its variance in the unstained control, that variance being a measure of the noise in that detector. Before the matrix is applied, the panel reports the complete pairwise cosine-similarity matrix of the reference spectra, the most similar pair, and the condition number of the system. For this panel, the most similar pair was CD3 PerCP-Cy5.5 against CD56 PerCP-eFluor 710, at 0.9009. Unmixing this reference set yields nine parameters (the seven antibodies, Pro12A, and autofluorescence), which are attached to each multicolour sample as additional channels alongside its 71 recorded ones.

##### ***Linking immunophenotype and biophysical state on the same cells***

We analysed peripheral blood, left either untreated (Control) or treated with sphingomyelinase (SMase), which hydrolyse sphingomyelin to ceramide[2]. They were stained with the panel described above together with Pro12A and acquired on the same instrument configuration as the single controls. The biophysics pipeline was run in its multiple cell type mode, which augments the four shared steps with an unmixing prerequisite before them and a cell-type gating step after them. The first step in this mode places two gates rather than one **(Supplementary Fig. 4a)**: a cell gate, and a singlet gate within it defined on FSC-A × FSC-H. Both gates follow a single shared or individual setting. The default in this mode is a shared gate, on the basis that samples acquired under one instrument configuration constitute one experiment. The second step is about which biophysical property is being measured and with which probe as described before. From the third step onwards the distribution, the population gates and the time-resolved plot are all evaluated within the singlet population, so that viability is determined on singlets and any cell type gated from the viable population is doublet excluded by construction.

The interpretation of the distribution differs in this mode, and the difference reflects the biology rather than a preference. A single cell type is interpreted as a graded series of states **(Supplementary Fig. 2)**. A mixture of cell types is interpreted for viability only, yielding two populations in every sample, Live and Dead. The reason is that in peripheral blood, the intermediate membrane order population consists largely of monocytes, whose membranes are more fluid than those of lymphocytes[2,5]. In the donor shown, the fit yielded Live at 96.4% and Dead at 3.6% from the distribution of membrane order of singlets **(Supplementary Fig. 4b)**. Moreover, the membrane order against acquisition time shows no significant drift over the 300 s acquisition shown. A membrane order ratiometric probe measurement is valid only while the probe remains in the outer-leaflet of the plasma membrane at the start of the run, and progressive internalisation over a long acquisition appears as a drift in this trace while remaining invisible in a usual histogram.

The final step constructs a single worksheet, rather than one per sample, on which the cell-type gating strategy is defined once and then applied to each donor in turn **(Supplementary Fig. 4c)**. The gates on this worksheet are ordinary shared gates, and the worksheet follows the sample browser. For these donors the strategy applied optional SSC-A × LiveDead to define live populations based on LiveDead staining after Live gating from membrane order probe; CD14 × CD3 to define monocytes and the CD14-negative fraction (86%); CD56 × CD3 within the negative fraction to define NK cells (9.7%), NKT-like T cells, CD3+CD56− T cells and the double-negative fraction; CD11c × CD19 within the double-negative fraction to define B cells and dendritic cells; CD8 × CD4 within the T cells to define CD4+ and CD8+ subsets; and CD45RA × CCR7 within C4+ and CD8+ subsets to define specific Naive, Temra, Effector Memory (EM), and Central memory (CM) cells. All these populations are descendants of the viable gate, so that each carries the viability assignment made on membrane order, and each is identified from unmixed abundances measured on the same events as the Pro12A signal. This yields a per-donor membrane order for each immune subsets, determined on the same cells from which the phenotype was assigned **(Supplementary Fig. 4d)**. Each panel compares the controls with SMase treated donors, with one value per donor as median, and is headed by the full path of the population through the gating hierarchy. All subsets reached significance between the groups. The experiment does establish that the pipeline delivers a biophysical readout resolved by cell type in primary human material, with identity and physical measurement derived from the same cells.

##### ***Biophysical phenotyping with a conventional cytometer***

The experiments so far were acquired on a spectral cytometer, and the panel described in the preceding section could not have been run without spectral flow. The pipeline, however, does not depend on that. Generalized polarization is the normalized difference between an ordered and a disordered emission band, and whether those two bands arrive as two of sixty-four detectors or as two filtered channels depends on the user's instrument access. The only step that differs is the model of spectral overlap, and thus the number of different antibodies users can include in the panel. Moreover, conventional cytometry relies on a small set of fixed dichroic and bandpass filters rather than a continuous detector array, which imposes a coarser effective spectral resolution. Because emission is integrated over comparatively wide, discrete windows, small wavelength shifts in the ordered and disordered bands could fall within the bandwidth of a single filter and become indistinguishable at the detector level. A spectral cytometer, by sampling emission across many narrower bins, preserves sensitivity to these finer shifts, which could capture minute changes in membrane order.

We acquired human peripheral blood on a conventional flow cytometry[5], stained with Pro12A together with a four-colour panel of antibodies. This instrument carries neither of the two detectors on which Pro12A’s bands are established on a Cytek Aurora (V1-A and V7-A) and instead collects the same two bands through filter blocks named after the dyes they were specified for, Pacific Blue and AmCyan. Membrane order on this platform is therefore (Pacific Blue-A − AmCyan-A)/(Pacific Blue-A + AmCyan-A). The reference set comprised six controls **(Supplementary Fig. 5)**: four antibody single stains on compensation beads, a Pro12A cell control, and an unstained cell control. The unstained tube and each bead tube received a coarse scatter gate traced as in the biophysics pipeline, and every control was then displayed on the detector identified for it, carrying the gate that defines the population contributing its signature **(Supplementary Fig. 5a-b)**. The bead controls each carry a negative and a positive gate drawn on the same tube and the cell controls a single refining gate; as in the spectral panel, the source of each negative baseline is recorded with the control rather than assumed, so that the beads are referenced to their own negative population and Pro12A to the separate unstained tube.

After compensation matrix is computed, the biophysics pipeline was run in its multiple cell type mode over six samples, three untreated and three treated with MBCD **(Supplementary Fig. 6)**. The cell gate was traced automatically and shared across the six samples, on the same reasoning as before, that samples acquired under one instrument configuration constitute one experiment **(Supplementary Fig. 6a)**. The membrane order distribution was fitted on the single boundary below the least ordered one, giving Live at 94% and Dead at 6% in the donor shown. Membrane order against acquisition time over the same population, showed no systematic drift over the acquisition, indicating that the probe remained in the outer leaflet of the plasma membrane for the duration of the run. The cell-type gating strategy was defined once on a single worksheet and applied to each donor in turn **(Supplementary Fig. 6b)**: CD14 × CD3 to separate monocytes from the CD14 negative fraction; CD56 × CD3 within CD14- fraction to define T cells, NK cells, NKT-like cells and the CD3−CD56− fraction; and CD19 × CD3 within CD3−CD56− fraction to define B cells. Percentages are those of the donor shown. Every one of these populations descends from the Live gate, so each carries the viability assignment made on membrane order, and each identity is read from compensated abundances measured on the events that also carry the Pro12A signal. Cholesterol depletion reduced membrane order in every lymphocyte subset examined **(Supplementary Fig. 6c)**: NK cells, T cells, B cells, and NKT-like cells showed significant decrease in membrane order. Monocytes did not change significantly. The direction of the effect agrees with the homogeneous cell line of Supplementary Fig. 2, in which the same treatment reduced membrane order.

#### Supplementary Note 2: Experimental methods

##### ***Cell line culture and treatments***

CEM (ATCC, CRL-2265) and K562 cells[1] were cultured in RPMI 1640 medium (Sigma-Aldrich) supplemented with 10% FBS (Sigma-Aldrich) under standard conditions. CEM cells are treated with 500 µL of medium mixture (0.12 g methyl-β-cyclodextrin (Sigma-Aldrich) in 10 mL supplemented RPMI 1640 medium) for 30 mins at 37 °C after being washed with PBS and centrifuged at 400g for 5 min. For each sample and treatment, $6 \times 10^5$ cells were used. Following incubation or before acquisition, cells were washed three times with PBS and transferred to flow tubes with the final volume of 200 µL PBS.

##### ***PBMCs isolation and freezing***

PBMCs were isolated from buffy coats obtained from Karolinska Hospital (covered by ethical permit Dnr 2025-01255-01, 2025-02-20). Briefly, 50 mL of buffy coat was diluted 1:1 with PBS containing 2% FBS and distributed equally into two 50 mL Falcon tubes. Then 15 ml of Lymphoprep™ (#18061, STEMCELL Technologies) were added to SepMate™ tubes (STEMCELL Technologies) through the central insert hole, and the diluted buffy coat was then layered on top at a 2:1 ratio (diluted buffy coat: Lymphoprep™) by pipetting along the tube wall. Tubes were centrifuged at 1200 × g for 30 minutes at ambient temperature (15–25°C) with acceleration set to 6 and deceleration to 3 (GT 2R Expert, FisherBrand). The upper layer enriched in mononuclear cells was poured off into a fresh 50 mL tube and washed with PBS + 2% FBS by centrifugation at 300 × g for 8 minutes at ambient temperature with brake on. Following the final wash, cells were resuspended in 50 mL PBS + 2% FBS, passed through a 70 µm cell strainer, and centrifuged at 200 × g for 10 minutes to remove platelets. The supernatant was discarded, and cells were resuspended at $4–5 \times 10^7$ cells/mL in 90% FBS + 10% DMSO, aliquoted into 1 mL cryotubes, and stored initially at −80°C before being transferred to liquid nitrogen for long-term storage.

##### ***PBMCs thawing and labelling***

Frozen PBMCs were thawed by gradual addition of a 10-fold volume of prewarmed RPMI 1640 medium supplemented with 10% FBS, followed by centrifugation at 400g for 5 min. Cells were processed in Eppendorf tubes at a final concentration of $6 \times 10^5$ cells per condition. For treated PBMCs, sphingomyelinase (1/100 dilution of 25 units) or MBCD-medium mixture described in cell line treatment section was applied. Samples were then washed with PBS to add multicolour antibody cocktail in staining buffer (Thermo Fisher). Untreated cells and beads (Thermo Fisher) were used to prepare single-stained controls. Staining was performed at 4 °C in the dark for 30 min, followed by PBS wash. Cells were then resuspended in 170 µl PBS in flow tubes for acquisition.

For spectral flow cytometry, PBMCs were stained with the following antibodies: anti-human CD3-PerCP-Cy5.5 (clone SK7, BioLegend), CD56-PerCP-eFluor 710 (clone CMSSB, Thermo Fisher), CD4-NovaFluor Yellow 660 (clone SK3, Thermo Fisher), CD197 (CCR7)-PE-Vio770 (clone REA108|TG8, Miltenyi Biotec), CD14-APC (clone

M5E2, BioLegend), CD19-Alexa Fluor 647 (clone HIB19, BioLegend), CD11c-APC-R700 (clone 3.9, BD Biosciences), CD45RA-APC-H7 (clone HI100, BD Biosciences), CD8a-APC-Fire 810 (clone SK1, BioLegend) and Fixable Viability Stain 570 (BD Biosciences). For conventional flow cytometry, PBMCs were stained with the following antibodies: anti-human CD56-PE (clone HCD56, BioLegend), CD3-PerCP-Cy5.5 (clone SK7, BioLegend), CD19-PE-Cy7 (clone SJ25C1, BioLegend), and CD14-Alexa Fluor 647 (clone M5E2, BioLegend).

##### *Flow cytometry acquisition*

For spectral flow cytometry[2], samples were acquired on a Cytek Aurora 5 lasers running SpectroFlo without any live unmixing applied. For conventional flow cytometry[5], samples were acquired on a BD FACSCanto II running FACSDiva v9.0, with a 405 nm, a 488 nm and a 640 nm laser. For membrane order measurement, samples were stained with Pro12A dye (0.6 µl of 200 µM dye in 200 µl PBS for 600,000 cells) for 1 min directly in the flow cytometry tubes immediately before the acquisition.
